# An environmental bacterium emerges as an avian pathogen: experimental evidence of *Castellaniella ginsengisoli* pathogenicity

**DOI:** 10.64898/2026.12.01.770706

**Authors:** Yi-Chen Luo, Jenny Nicholds, Daniel Sebastian, Yu-Yang Tsai, Natalie Poole, Grazieli Maboni

**Author notes:** Address correspondence to Grazieli Maboni.

## Abstract

Environmental bacteria represent an underrecognized source of emerging pathogens, yet their capacity to cause disease often remains experimentally unverified. *Castellaniella*, historically regarded as an environmental bacterium, has increasingly been associated with infections across diverse animal hosts, including recurrent outbreaks in chickens. However, its role as a primary pathogen remains unconfirmed. Therefore, this study aimed to establish an *in vivo* infection model and demonstrate the pathogenicity of *Castellaniella ginsengisoli* by fulfilling Koch’s postulates. We conducted a two-week trial using 60-week-old commercial chickens raised under standard commercial conditions. Birds were inoculated with *C. ginsengisoli* via oral (PO), subcutaneous (SC), or intramuscular (IM) routes. While the PO group remained clinically unaffected, birds in the SC and IM groups developed clinical signs in two forms. The acute form was characterized by mortality within the first week, with gross lesions of splenomegaly and hepatomegaly with diffuse white foci and hemorrhages. Microscopic examination of these organs showed granulomatous inflammation. Birds surviving the first week developed a chronic form, characterized by mild systemic involvement and localized leg inflammation. Pure cultures of *C. ginsengisoli* were obtained from lesions in the liver, spleen, follicles, and hock joints, providing evidence of its role as a primary pathogen in support of Koch’s postulates. This study is the first to validate the pathogenicity of *C. ginsengisoli* and establish an animal model prototype, providing a platform to dissect its mechanisms of pathogenicity.

**IMPORTANCE:** The emergence of pathogenic bacteria from environmental reservoirs remains poorly understood, particularly when experimental evidence of pathogenicity is lacking. *Castellaniella ginsengisoli* has historically been regarded as a soil bacterium, but in this study, we provide the first experimental evidence of its pathogenicity in chickens, meeting the criteria outlined by Koch’s postulates. We also establish an *in vivo* infection model that reproduces both acute systemic and chronic localized disease, consistent with clinical observations in naturally infected birds. This study provides a foundation for investigating the mechanisms underlying *Castellaniella*’s pathogenicity and raises awareness of the need to improve diagnostic capabilities, while reassessing the pathogenic potential of historically overlooked environmental bacteria.

## INTRODUCTION

*Castellaniella ginsengisoli* is a Gram-negative, motile, and β-glucosidase-producing bacterium in the family *Alcaligenaceae.* It was first described in 2009 in South Korea, isolated from the soil of a ginseng field (1). Like *C. ginsengisoli*, other species from the genus are predominantly found in the environment. Known for their resilience, *Castellaniella* species have been recovered from diverse habitats, including wastewater sludge, oil-contaminated seawater, animal litter, and heavy metal-contaminated water (2–4). While *Castellaniella* was rarely connected to clinical cases in the past, increasing reports of animal infections suggest that its pathogenic potential may have been overlooked.

*Castellaniella* has been detected across diverse mammalian wildlife, including marine harbor porpoises (Phocoena phocoena) (5) and terrestrial Daurian pikas (Ochotona dauurica) (6). Beyond wildlife, its host range extends into food and companion animals closely integrated with human activity, such as chickens and dogs (7, 8). This proximity to human populations raises concerns about human health implications. Despite these increasing detections, the true clinical burden of *Castellaniella* across both animal and human populations is likely still underestimated, as the lack of reliable diagnostic tools prevents routine detection. Currently, routine identification of *Castellaniella* via Matrix-Assisted Laser Desorption/Ionization-Time of Flight Mass Spectrometry (MALDI-TOF MS) is hindered by its underrepresentation in mass spectrometry reference databases. Although metagenomic sequencing can detect and identify *Castellaniella* spp. directly from clinical specimens (7), this approach requires substantial sequencing and bioinformatic infrastructure and is not yet practical for routine diagnostic use.

Across all reported host species, recurrent outbreaks in commercial poultry offer the most compelling evidence that *Castellaniella* is an emerging pathogen. Between 2018 and 2023, our group identified 22 *Castellaniella* outbreaks in commercial chickens across Georgia, United States, in which affected birds exhibited lameness, swollen wattles, and high mortality rates (8). Whole-genome sequencing confirmed that all clinical isolates recovered from these cases belonged to a single species, *C. ginsengisoli* (9). All these isolates were not susceptible to penicillin, an antibiotic commonly used in broiler breeder chickens, and harbored a suite of putative virulence-associated genes linked to secretion systems, immune resistance, evasion, nutrient scavenging, motility, and adherence (10). Taken together, the genetic repertoire suggests that *Castellaniella* can withstand antimicrobial pressures and possesses pathogenic potential beyond opportunistic infection.

Notably, commercial broiler breeders are the only avian host in which *Castellaniella* infections have been reported (8). This host specificity may be driven by their genetic background, husbandry practices, and physiological stressors including feed restriction, housing transfers, mating, and egg production. Additionally, the detection of *C. ginsengisoli* in poultry litter (11) suggests an environmental reservoir. Under commercial conditions, contaminated litter could lead to infection either via oral ingestion or through skin and muscle trauma from mating and management activities, making oral, subcutaneous, and intramuscular inoculation the most biologically relevant routes to evaluate.

To investigate *Castellaniella* pathogenicity and address the lack of an animal model, we developed an *in vivo* challenge model to test the ability of *C. ginsengisoli* to induce disease in commercial chickens. We evaluated oral, subcutaneous, and intramuscular routes of infection and characterized clinical presentation, lesion development, and tissue distribution. Our findings provide the first experimental evidence of *C. ginsengisoli* as a primary animal pathogen.

## MATERIALS AND METHODS

### Experimental conditions and housing facilities

Commercial broiler breeder hens were donated by a commercial producer for this study. Before the experiment, all birds were screened via routine company protocol and confirmed negative for *Mycoplasma gallisepticum* and *Mycoplasma synoviae*. Clinical examinations were performed by a board-certified avian medicine veterinarian to ensure the hens were clinically healthy before inclusion in the study. The hens were housed in facilities designed to simulate a commercial production environment. The ambient temperature was maintained at a constant 70 ± 2°F (21 ± 1°C), and a photoperiod of 16 hours of light and 8 hours of dark was provided. Birds had access to a farm-formulated mash feed and ad libitum water. Nesting boxes equipped with wooden perches were included to encourage natural nesting and jumping behaviors. To mitigate potential stress from relocation, all birds were given a 7-day acclimation period before the start of the experimental challenge. The acclimation period allowed for the establishment of baseline health status, ensuring that any subsequent clinical signs observed following inoculation, such as lethargy, were a direct result of bacterial challenge rather than environmental or relocation stressors.

### Inoculum preparation

Pure *C. ginsengisoli* isolates, originally cultured from clinical chicken lesions, were obtained from the Poultry Diagnostic Research Center (PDRC) at the University of Georgia. To increase the likelihood of successfully reproducing the clinical infection, two *C. ginsengisoli* isolates (145852 and 143751) were selected based on whole-genome analysis, which indicated that these isolates were representative of the dominant phylogenetic cluster among *C. ginsengisoli* isolates (10). This ensured that the selected isolates were representative of the most prevalent and potentially pathogenic genotypes. Second, the two isolates exhibited the two most prevalent colony morphologies: the mucoid form and the non-mucoid form with an entire margin as previously described by our group (10). By including both, we increased the likelihood of successful disease reproduction by capturing the phenotypic diversity associated with potential virulence. Third, both isolates were recovered in pure primary culture from their respective clinical lesions, suggesting that *C. ginsengisoli* served as the primary etiology in these cases.

The selected pure *C. ginsengisoli* isolates were first cultured on 5% sheep blood agar plates, and colonies from these plates were used to prepare a bacterial suspension in sterile saline to a turbidity equivalent to a 0.5 McFarland standard. We used 2 mL of this suspension to inoculate 40 mL of Luria-Bertani (LB) broth, which was then incubated for approximately 12 hours at 37°C with agitation at 80 rpm. The resulting overnight culture was centrifuged at 8000g for 5 minutes, and the bacterial pellet was subsequently resuspended in an appropriate volume of sterile saline to achieve the final optical density of 1.2 at 600nm (OD _600_), corresponding to a concentration of approximately 1 x 10^9^ (CFU/ml). The final inoculum for the challenge consisted of a 1:1 cocktail of the two prepared isolate suspensions.

### Experimental design

Twenty-four commercial chickens (60 weeks of age) were divided into 4 groups (n=6), based on the inoculation route: subcutaneous (SC; cervical region), intramuscular (IM; pectoralis major), oral (PO; via crop gavage needle), and a negative control (NC; receiving SC, IM, and PO inoculations). Birds were inoculated with 0.5 mL of the suspension described above, corresponding to a challenge dose of approximately 5 × 10⁸ CFU per bird. The negative control group received an equal volume of sterile saline. Birds were examined twice daily for clinical signs, including inactivity, labored breathing, snicking, lameness, ruffled feathers, and fever (>107℉). On day 6 post-inoculation (DPI) (Week 1), two birds displaying the most severe clinical signs in each group were euthanized for sampling, while all remaining birds were euthanized on 15 DPI (Week 2). During the trial, if birds were suspected of being septic, blood samples were collected as needed. If a bird reached the humane endpoint, defined by fever for three consecutive days or severe depression resulting in a lack of food and water consumption, it was euthanized before the predetermined examination time points.

Necropsies were performed on all birds that died or were euthanized, whether upon meeting humane endpoints or during scheduled sampling at 6 and 15 DPI. Birds were examined for gross lesions in the wattles, liver, spleen, follicles, and legs, including the femoral heads, knees, and hock joints. When lesions were present, affected tissues were collected for histopathology, bacterial culture, and/or molecular detection of bacteria. Although multiple diagnostic methods were used, successful bacterial recovery from lesions was the sole criterion for fulfilling Koch’s postulates. This animal study was conducted in accordance with protocols approved by the Institutional Animal Care and Use Committee (IACUC) at the University of Georgia (Protocol Number: A2023 05-029-Y1-A1).

### Postmortem evaluation and histopathology

Chickens were euthanized by cervical dislocation at the scheduled sampling time points or upon meeting the predetermined humane endpoints. They were opened aseptically, and a systematic gross examination of the target organs was performed to identify and document lesions. The severity of lesions in the liver, spleen, and legs was scored based on the standard shown in Table 1 and Supplemental Figures 1 to 3. Affected tissues, including the liver, spleen, hock joints, femoral heads, and follicles, were collected for histopathology and bacterial culture.

**Table 1.** Comparison of clinical signs and organ gross lesion scores in commercial chickens challenged with *C. ginsengisoli* across inoculation routes during Week1 and Week2.

| Time Point | Rout<sup>*</sup> | Clinical Signs | Lesion Score<sup>†</sup> |  |  | Disease Presentation |
|  |  |  | Liver | Spleen | Leg |  |
|---|---|---|---|---|---|---|
| Week 1 | NC | None | 1 (1-1) | 1 (1-1) | 1 (1-1) | None |
|  | PO | None | 1 (1-1) | 1 (1-1) | 1 (1-1) | None |
|  | SC | Birds developed varying degrees of lethargy, weakness and anorexia, with severe cases necessitating early humane euthanasia | 2 (2-4) | 2 (2-2) | 1 (1-1) | Acute systemic |
|  | IM |  | 4 (3-4) | 3 (3-4) | 1 (1-1) | Acute systemic |
| Week 2 | NC | None | 1 (1-1) | 1 (1-1) | 1 (1-1) | None |
|  | PO | None | 1 (1-1) | 1 (1-1) | 1 (1-1) | None |
|  | SC | Birds that survived into the second week typically reached the study endpoint. Despite exhibiting early lethargy and decreased activity during the first week, they maintained feed and water intake. Rather than progressing to fatal systemic illness, these birds developed lameness characterized by limping, an altered gait and a reluctance to walk. The sole exception was one bird in the IM group, which experienced a relapse at 12 DPI, necessitating euthanasia | 2 (1-3) | 2 (1-2) | 2 (1-4) | Chronic localized inflammation |
|  | IM |  | 2 (2-4) | 2 (1-4) | 2 (1-3) | Acute systemic or chronic localized inflammation. |

<sup>\*</sup>**Route** (n= 6 birds per group): NC = Negative Control; PO = oral administration; SC = Subcutaneous injection; IM = Intramuscular injection.
<sup>†</sup>**Lesion scores are presented as the median score with the full range in parentheses. Gross lesion scoring criteria: Liver:** 1 = Normal; 2 = Mild hepatomegaly or few sites of white foci or hemorrhages; 3 = Hepatomegaly with diffuse small white foci and/or hemorrhages; 4 = Hepatomegaly with diffuse medium to large white foci and/or hemorrhages. **Spleen:** 1 = Normal; 2 = Mild to moderate splenomegaly may be accompanied by a few white foci or hemorrhages; 3 = Splenomegaly with diffuse medium to large white foci and/or hemorrhages; 4 = Complete coagulative necrosis. **Leg:** 1 = Normal; 2 = Mild fluid accumulation, hemorrhage, or single-sided femoral head necrosis; 3 = Bilateral femoral head necrosis; 4 = Bilateral tenosynovitis with increased turbid yellow fluid.

Tissues from the liver, spleen, femoral head, hock joints, and follicles were collected during the necropsy and fixed in 10% neutral-buffered formalin. Representative samples were trimmed, placed in cassettes, and embedded in paraffin according to standard protocols. Sections were then cut and routinely stained with hematoxylin and eosin (H&E). Calcified tissues, such as tendons or the femoral head, were placed in a decalcification agent (Kristensen’s solution) until pliable for processing. Finally, H&E-stained sections were examined by light microscopy.

### Bacterial culture and identification

All collected tissue samples were first rinsed three times with PBS to remove any superficial bacterial contamination. Subsequently, a small tissue cube was incised and homogenized in a 2 mL ceramic-bead tube (Omni International, Georgia, USA) containing PBS using a BEAD RUPTOR ELITE bead mill homogenizer (Omni International, Georgia, USA). The homogenate was further plated on 5% sheep blood agar for bacterial culture. Swabs were taken from both the femoral head and hock joints for subsequent bacterial culture. Blood samples were collected from the brachial vein and inoculated into BD BACTEC^TM^ Peds Plus vials (SKU: 442020) (Becton Dickinson, UK). Vials were incubated for 5 days in a BD BACTEC FX40 system (Becton Dickinson, UK) to monitor for bacterial growth. To prevent potential contamination, the venipuncture site was thoroughly disinfected by performing three alternating cleansings with 70% alcohol wipe and chlorhexidine antiseptic. For cultured colonies suspected to be *C. ginsengisoli*, species identification was further confirmed by MALDI-TOF (Vitek MS) (bioMérieux, Marcy-l’Étoile, France) or Sanger sequencing of the 16S rRNA gene (12). The species identification of concurrent secondary or bystander bacteria was also confirmed by MALDI-TOF.

### Statistical analysis

The Kruskal-Wallis test with Dunn’s multiple-comparison post hoc test was used to compare lesion scores among the treatment groups. GraphPad Prism (v.10.6.1) was used for statistical analysis and for graph generation, with statistical significance set as P<0.05.

## RESULTS

### SC and IM inoculation induce disease in commercial birds

We evaluated the clinical presentation, disease progression, and lesion development over a two-week period after challenge with *C. ginsengisoli*. A total of 24 chickens were included in the study, comprising 18 chickens challenged with *C. ginsengisoli* (6 PO, 6 SC, and 6 IM), and 6 unchallenged birds (NC). Of the 18 challenged birds, 12 developed clinical signs and gross lesions (6/6 SC, 6/6 IM, and 0/6 PO), whereas all 6 negative control birds remained clinically unaffected. While the PO and NC groups did not exhibit clinical signs of disease and showed no gross lesions throughout the trial (Table 1), both the SC and IM groups consistently induced disease.

The average combined lesion scores of liver, spleen, and leg showed that both the SC (P = 0.0401) and IM (P = 0.0020) routes yielded higher overall lesion scores than the NC and PO groups (Figure 3A). Further, both the SC (P = 0.0409) and IM (P = 0.0017) inoculation routes induced significantly more severe liver lesions than the negative control (Figure 3B). Regarding spleen lesions, only the IM (P = 0.0038) route reached statistical significance, whereas the SC group showed only numerical differences relative to the negative control (Figure 3C). Finally, although both parenteral routes resulted in higher median leg lesion scores, neither the SC nor the IM group reached statistical significance compared with the negative control (Figure 3D). In general, although both the IM and SC groups induced disease, the IM route tended to induce the acute form of the disease with more severe visceral lesions, whereas the SC route was more likely to induce the chronic form, with birds surviving long enough to develop lameness (Table 1).

### Characterization of acute and chronic *C. ginsengisoli* infection presentation

Following inoculation, *C. ginsengisoli* infection manifested in two forms: an acute systemic presentation and a chronic localized presentation. The acute form manifested as a severe systemic infection shortly after inoculation; affected birds exhibited profound lethargy, anorexia, and mortality. Birds that suffered from this form either died or met the humane euthanasia standard during the first week (Table 1). Pathologically, this form was defined by marked visceral involvement. Enlarged livers and spleens exhibited diffuse white foci and petechial to ecchymotic hemorrhages extending into the parenchyma, while ovarian follicles demonstrated lesions ranging from coagulation to complete atresia. No lameness or joint lesions were observed in these acutely affected birds, with leg lesion scores remaining at 1 (Table 1, Figure 1). In contrast, the chronic form was generally observed in birds that survived into the second week, presenting as subclinical systemic disease with localized inflammation. These birds maintained a normal appetite but developed mild-to-moderate lameness in the second week (Table 1). Visceral involvement in the chronic form was relatively mild, characterized by sparse white foci and mild hepatosplenomegaly. However, the joint pathology was more prominent, characterized by femoral head necrosis, swollen knee and hock joints with intra-articular yellow fluid accumulation (Figure 1).

**Figure 1.**
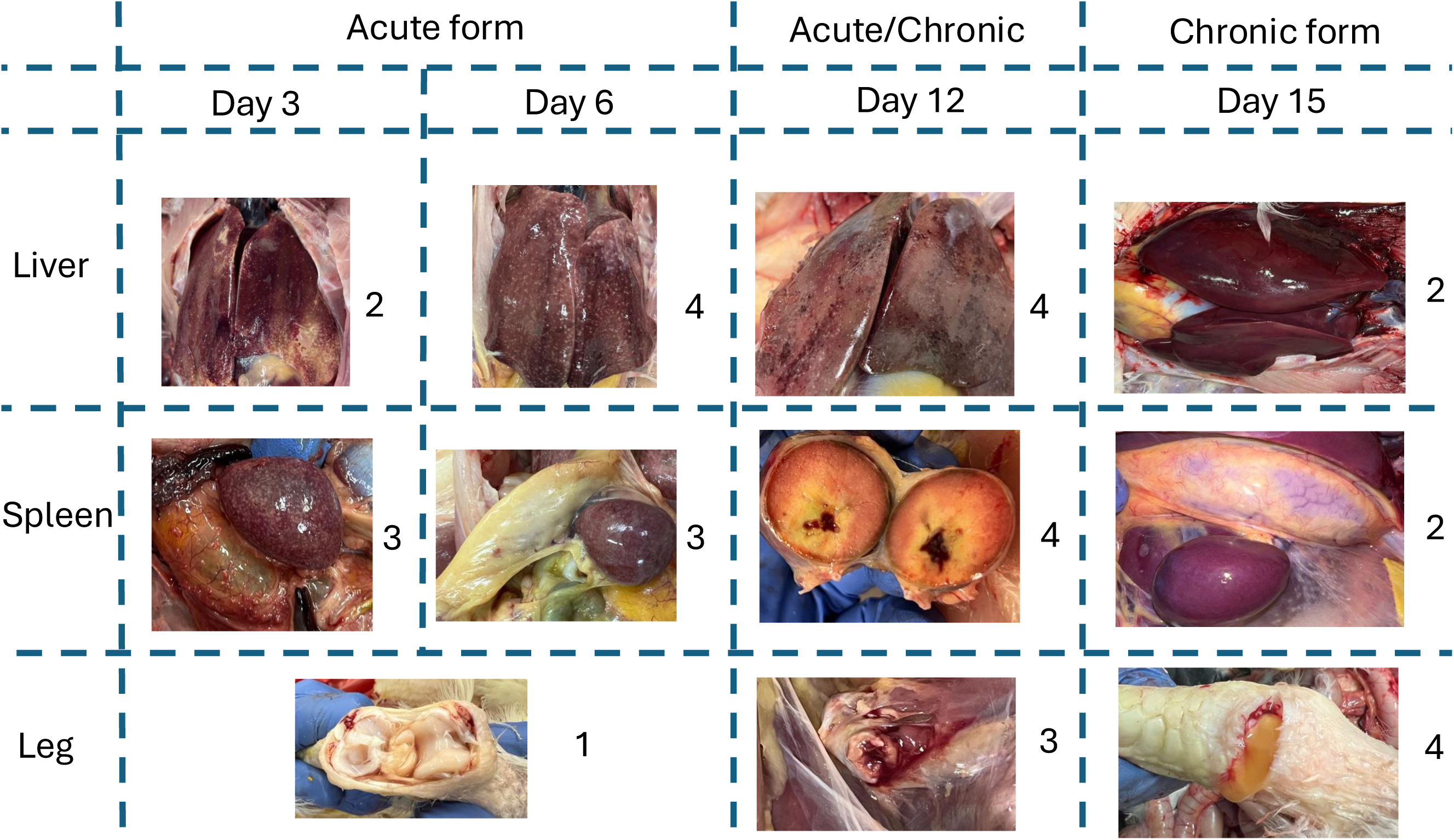
Progression of gross lesions and lesion scores following experimental inoculation of *C. ginsengisoli* in chickens. Lesioned organs sampled at each time point were assigned a lesion score indicating ascending severity with a scale of 1 to 4. At 3 and 6 days post-infection (DPI) (acute form), livers and spleens were enlarged with diffuse miliary white foci and parenchymal hemorrhages, while there was no lesion in the leg. At 12 DPI (acute/chronic form), the liver was enlarged with diffuse miliary white foci and parenchymal hemorrhages, and the spleen was enlarged with multifocal to coalescing pale regions and hemorrhages. The leg lesions were beginning to emerge, presenting as mild to moderate femoral head necrosis. At 15 DPI, the visceral lesion was mild, but leg lesions were consistently observed, including bilateral hock joint swelling with increased intra-articular yellow fluid and femoral head necrosis.

### Experimental infection produces granulomatous histopathological lesions

The commercial chickens in the negative control group exhibited hepatic glycogen and lipid vacuolar changes, perivascular lymphoid aggregates, and normal splenic lymphoid follicular hyperplasia. Hence, these lesions were considered non-significant background lesions in this broiler breeder flock and were excluded from challenge-related pathology.

#### Liver

For samples collected during Week 1, livers showed severe multifocal-to-coalescing granulomatous inflammation that disrupted the normal hepatic architecture (Figure 2A). Granulomas featured a central core containing heterophils mixed with eosinophilic material and dense bacterial colonies, surrounded by epithelioid macrophages, multinucleated giant cells, and necrotic hepatocytes (Figure 2B). In less affected regions, there was marked expansion of hepatic cords and sinusoids by extramedullary granulopoiesis. By Week 2, the less-affected livers demonstrated diffuse sinusoidal congestion and moderate extramedullary hematopoiesis surrounding the portal area.

**Figure 2.**
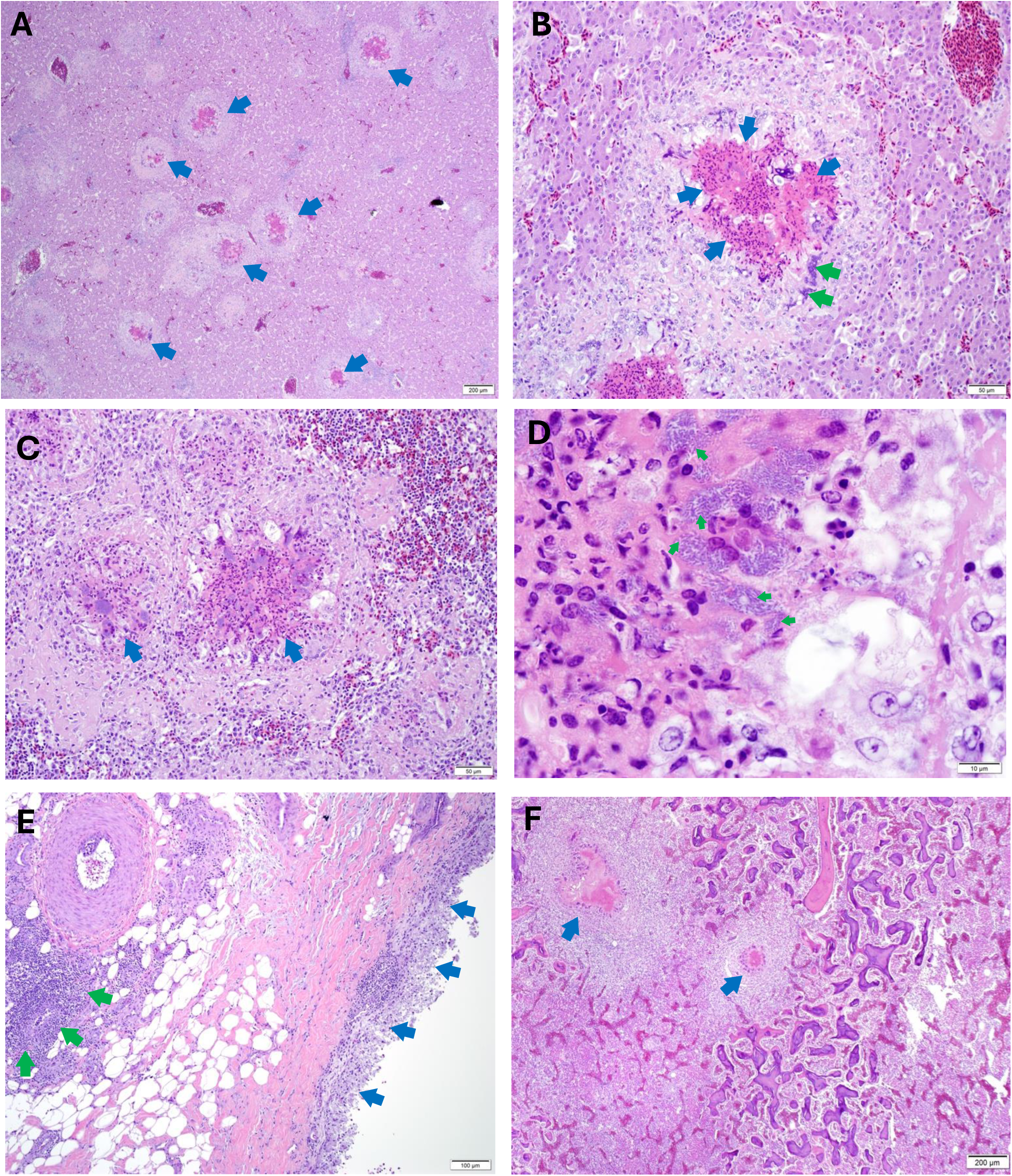
Histopathological examination of affected tissue from *C. ginsengisoli* challenged commercial chickens. (A) Low-magnification view of an acute-form liver sample from Week 1. The liver exhibited multifocal to coalescing granulomatous inflammation (blue arrows) disrupting the normal hepatic architecture. (B) High magnification of an acute-form liver sample from Week 1. Each granuloma was characterized by a central core (blue arrows) of degenerated heterophils, eosinophilic material, and large colonies of bacterial aggregates, surrounded by epithelioid macrophages and multinucleated giant cells (green arrows). (C) Low-magnification view of an acute-form spleen sampled in Week 1. The spleen exhibited multifocal to coalescing granulomatous inflammation (blue arrows) disrupting the normal splenic architecture. (D) High magnification of an acute-form spleen sampled in Week 1. Rod-shaped bacterial colonies (green arrows) were at the center of the necrotic debris. (E) Tenosynovitis sampled at Week 2. The inner and outer synovial linings (blue arrows) were mildly thickened by hypertrophic synoviocytes. Blood vessels adjacent to the dermis were surrounded by lymphocytes and plasma cells (green arrows). (F) Femoral head necrosis sampled at Week 2. The bone marrow and trabeculae were multifocally expanded and effaced by granulomatous inflammation (blue arrows).

#### Spleen

At Week 1, severely affected spleens exhibited multifocal to coalescing granulomatous inflammation disrupting the normal splenic structure (Figure 2C). Granulomas featured a central core with heterophils admixed within eosinophilic material surrounded by epithelioid macrophages, multinucleated giant cells, necrotic cellular debris, and fibrin (Figure 2C). At high magnification, rod-shaped bacterial colonies were present at the center of the necrotic debris (Figure 2D). By Week 2, the less-affected spleens maintained their tissue structure, showing only multifocal parenchymal fibrin deposition.

**Figure 3.**
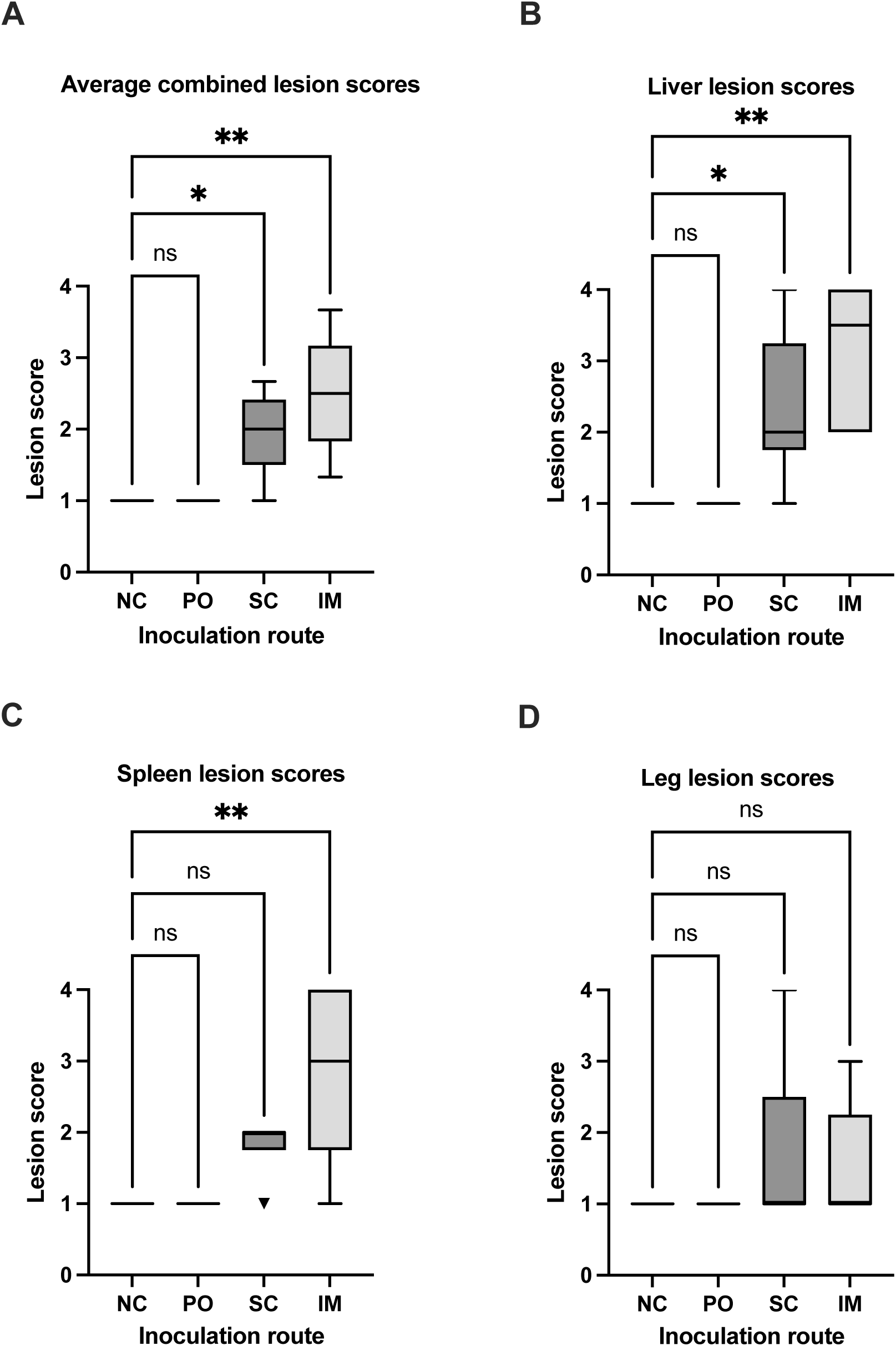
Comparison of lesion scores in chickens following experimental inoculation with *C. ginsengisoli* via oral, subcutaneous, and intramuscular routes. (A) Average combined lesion scores (Each data point represents the mean score of liver, spleen, and leg lesions per individual bird; n=6 per group). (B) Liver lesion scores. (C) Spleen lesion scores. (D) Leg lesion scores. NC = negative control, PO = oral, SC = subcutaneous, IM = intramuscular. Statistical significance is indicated as follows: NS= non-significant (P ≥0.05);* = P<0.05 and ** = P< 0.01.

#### Tendon and bone marrow

While the tendon sheaths were unaffected during Week 1, significant joint pathology developed by Week 2. The most affected tendon had a focal area of the tendon sheath expanded by small aggregates of heterophils and macrophages, admixed with cellular debris, fibrin, plump fibroblasts, and edema, disrupting the adjacent connective tissue. The inner and outer synovial linings were mildly thickened by hypertrophic, plump synoviocytes. Blood vessels adjacent to the dermis were surrounded by lymphocytes and plasma cells (Figure 2E). In birds with femoral head necrosis by Week 2, the bone marrow and trabeculae were effaced by multifocal, various-sized necrotic foci composed of an eosinophilic cellular debris core, admixed with heterophils, lymphocytes, macrophages, and large aggregates of bacterial colonies. The adjacent bone trabeculae were fragmented, irregular, and basophilic. Numerous multinucleated giant cells were along the margins of necrotic bone and surrounding inflammatory foci (Figure 2F).

#### Follicle

Affected follicles exhibited granulomatous inflammation, characterized by a well-demarcated granuloma composed of a central core of necrotic eosinophilic material admixed with heterophils and scattered suspected bacterial colonies, surrounded by epithelioid macrophages, multinucleated giant cells, and fibrous connective tissue (data not shown).

### Recovery of *C. ginsengisoli* from lesions suggests causality

All lesioned tissues were cultured on solid media while the unlesioned tissues were randomly selected for aerobic bacterial culture. *C. ginsengisoli* was not present in any of the cultures from unlesioned tissues. Among the 12 birds presenting with clinical signs and lesions, evidence of fulfillment of Koch’s postulates was observed in 7 birds (3/6 SC and 4/6 IM), in which *C. ginsengisoli* was recovered on blood agar and its genus and species confirmed by 16S rRNA gene sequencing. The bacterial recovery from lesioned tissues varied by time, tissue, and inoculation route (Table 2). Specifically, Week 1 tissue cultures recovered *C. ginsengisoli* from two livers (one SC, one IM), three spleens (one SC, two IM), and two ovarian follicles (one SC, one IM), whereas all leg tissues remained culture negative. In contrast, Week 2 tissue cultures yielded positive results from only one spleen (IM), one ovarian follicle (IM), and one leg (SC) (Table 2). Representative plate images of *C. ginsengisoli* recovered on blood agar from lesioned tissues are shown in Figure 4. A total of 12 blood samples were cultured in blood culture bottles, with 8 collected during Week 1 (3 DPI) and 4 collected during Week 2 (12 DPI) (Table 2). *C. ginsengisoli* was recovered exclusively at 3 DPI, yielding 4 positive cultures (two SC, two IM). All remaining blood samples, including those from the NC and PO groups and all samples collected at 12 DPI, were negative (Table 2).

**Figure 4.**
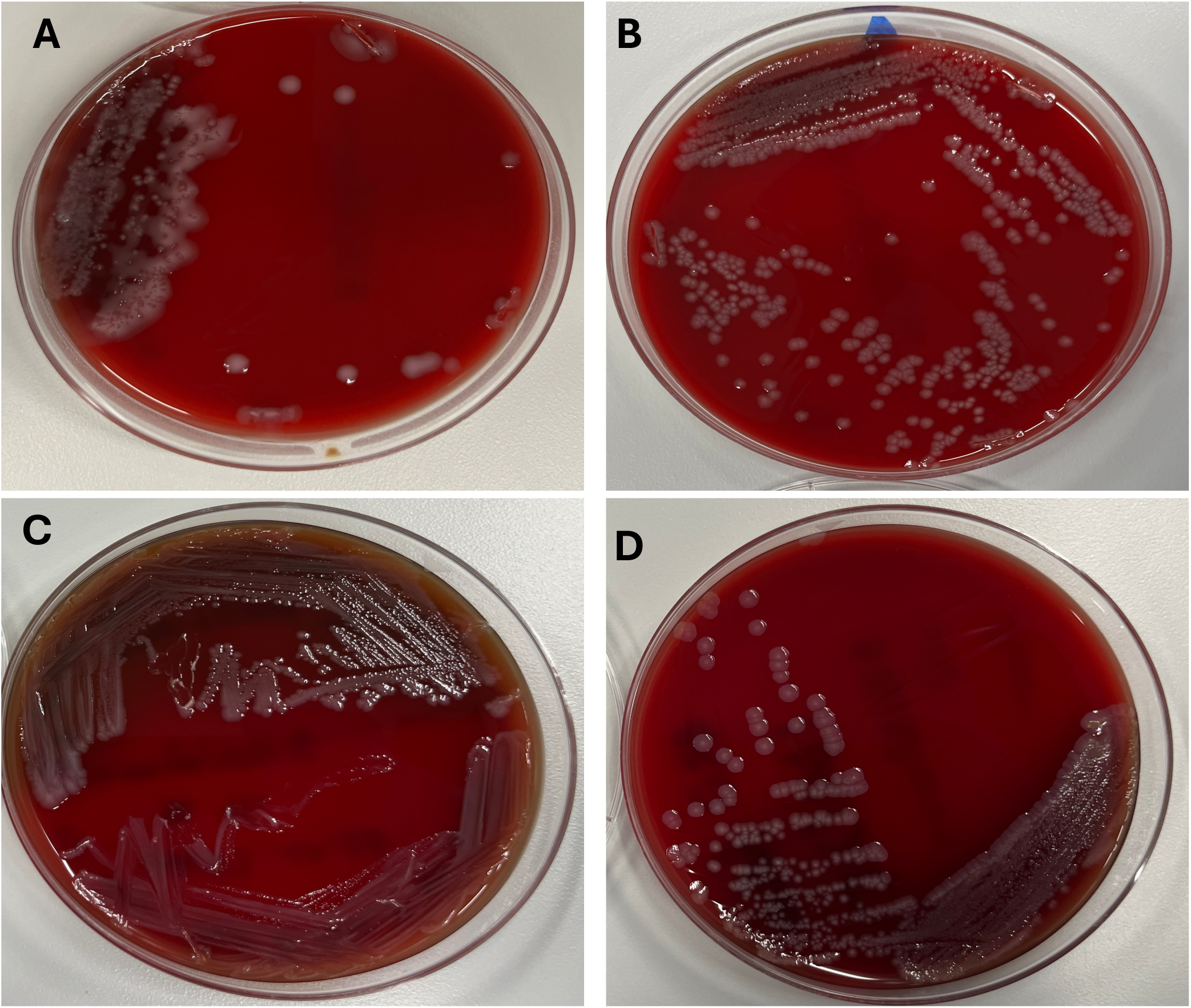
Culture recovery of *C. ginsengisoli* from lesioned tissues of experimentally inoculated commercial chickens. Bacterial colonies from (A) liver, (B) spleen, (C) hock joint, and (D) ovarian follicle. Species identity of the recovered isolates was confirmed by MALDI-TOF MS and 16S rRNA gene sequencing.

**Table 2.** Temporal recovery of *C. ginsengisoli* from sampled tissues and the fulfillment of Koch’s postulates from commercial chickens following subcutaneous or intramuscular inoculation.

| Time point | Route<sup>*</sup> | Bacterial recovery from tissues<sup>†</sup> |  |  |  |  | Fulfillment of Koch’s postulates<sup>a</sup> |
|  |  | Blood<sup>b</sup> | Liver | Spleen | Leg | Ovarian follicle |  |
|---|---|---|---|---|---|---|---|
| Week 1 | NC | 0/2/0 | 0/2/0 | 0/2/0 | 0/3/0 | 0/0/0 | 0/3 |
|  | PO | 0/0/0 | 0/2/0 | 0/2/0 | 0/2/0 | 0/0/0 | 0/2 |
|  | SC | 2/3/3 | 1/3/3 | 1/3/3 | 0/2/0 | 1/2/2 | 2/3 |
|  | IM | 2/3/3 | 1/3/3 | 2/3/3 | 0/2/0 | 1/1/3 | 3/3 |
| Week 2 | NC | 0/0/0 | 0/0/0 | 0/0/0 | 0/0/0 | 0/0/0 | 0/3 |
|  | PO | 0/2/0 | 0/0/0 | 0/1/0 | 0/1/0 | 0/1/0 | 0/4 |
|  | SC | 0/1/3 | 0/2/2 | 0/1/2 | 1/2/2 | 0/0/3 | 1/3 |
|  | IM | 0/1/3 | 0/2/3 | 1/1/2 | 0/3/2 | 1/1/2 | 1/3 |

<sup>\*</sup> SC = Subcutaneous injection; IM = Intramuscular injection.
<sup>†</sup> Number positive/Number of tissues sampled/Number of birds with lesions or clinical signs.
<sup>a</sup> Fulfillment of Koch’s postulates was defined by identifying lesions and successfully recovering *C. ginsengisoli* via conventional culture per bird. The cell showed the Number of birds that fulfilled Koch’s postulate/ Number of birds
<sup>b</sup> Blood samples were taken at 3 days post-inoculation (DPI) for Week 1 and 12 DPI for Week 2.

Among the 7 birds from which *Castellaniella* was recovered on blood agar, 4 birds were cultured with *C. ginsengisoli* alone (SC Bird 6, SC Bird 2, IM Bird 6, and IM Bird 1), whereas 3 birds had concurrent isolation of light growth of *Achromobacter xylosoxidans* from a separate organ (SC Bird 4, IM Bird 2, and IM Bird 5) (Supplemental Table 1). An additional 5 birds yielded single colonies or light growth of other bacteria alone without *C. ginsengisoli* recovery, comprising 3 birds yielding only *A. xylosoxidans* (PO Bird 1, PO Bird 5, and SC Bird 1x), 1 bird yielding only *Aerococcus viridans* (SC Bird 5), and 1 bird yielding only *Escherichia coli* (PO Bird 4) (Supplemental Table 1). Notably, concurrent bacterial isolation did not appear to increase disease severity, as these birds (SC Bird 4, IM Bird 2, and IM Bird 5) did not exhibit the highest overall lesion scores (Supplemental Table 2).

## DISCUSSION

*Castellaniella,* a bacterium conventionally considered environmental, has increasingly been reported in clinical cases in animals. Its repeated detection in multiple animal species living in close interface with humans may underscore a broader potential health concern. This study is the first to provide an *in vivo* animal prototype and experimental evidence of *C. ginsengisoli* pathogenicity. This study also provides evidence that *C. ginsengisoli* acts as a primary pathogen in chickens, meeting the criteria outlined by Koch’s postulates. We also evaluated three distinct routes of inoculation and demonstrated that *C. ginsengisoli* can enter via wounds to induce systemic disease in less than a week and chronic localized disease by the second week.

*Castellaniella* may establish infection in chickens through skin or muscle wounds (Table 1, Figure 3), resulting in systemic or localized infection similar to other bacterial pathogens of chickens (13). Since *Castellaniella* is present in poultry litter and tick microbiota (11, 18), we hypothesized that the bacteria may enter through external parasite vectors or contaminated fomites. However, in these cases, the field exposure is more likely to involve low-dose continuous exposure rather than the high-dose bolus challenge tested in this study. Hence, lowering the inoculation dose may result in a milder clinical presentation, a prolonged disease course, and localized inflammation, as observed in some naturally occurring cases (8).

*C. ginsengisoli* infection manifested in two clinical forms in this study. The acute form induced severe systemic infections, characterized by marked lesions in the liver and spleen, with mortalities as early as two days post-infection. In contrast, the chronic form of infection presented with subclinical signs, localized inflammation, and only mild lesions in the internal organs. These findings mirror the patterns documented in the naturally occurring cases of *Castellaniella* in commercial chickens (8). Furthermore, our results suggest that during a natural outbreak, a spike in mortality may precede the onset of lameness rather than occurring simultaneously. This dual presentation also resembles the acute and chronic infection patterns seen in *Pasteurella multocida* infections in birds (19–22). Although meeting the criteria for Koch’s postulates may establish disease causation for *C. ginsengisoli*, it does not explain how the pathogen induces disease, nor does it account for differences in disease presentation. Currently, the mechanisms by which *Castellaniella* modulates its virulence to drive infection toward an acute or chronic form remain unknown; however, it is not unreasonable to hypothesize that it employs strategies like those of *Pasteurella*. In support of this hypothesis, our previous study identified various putative genes involved in biofilm formation and homologs to *Pasteurella* virulence factors within the *Castellaniella* genome (10). The *in vivo* infection model established in this study provides an important platform for validating the role of these putative virulence genes and for unveiling the pathogenesis of *Castellaniella*.

Beyond the previously reported wattles and hock joints in natural cases (8), our results indicate that internal organs, such as the liver, spleen, and ovarian follicles, were primary sites of *C. ginsengisoli* infection. Positive *C. ginsengisoli* cultures were most frequent in the spleen, followed by the follicles (Table 2). This finding mirrors observations in turkeys challenged oculo-nasally with *Pasteurella*, in which high bacterial loads aggregated in the spleen, suggesting splenic sequestration or replication (23). In contrast, retrieval of *Castellaniella* from liver tissues was time-sensitive. Despite exhibiting severe lesions, *C. ginsengisoli* could not be cultured from the liver when necropsies were performed more than three days post-challenge. Similar results have been documented with other pathogens such as *Gallibacterium anatis*, where bacterial load in the liver and spleen decreased drastically within 24 hours post-intravenous challenge (24, 25). Furthermore, the ability to reside intracellularly is a trait shared by multiple members of the *Alcaligenaceae* family. Such ability allows the bacteria to evade host immune responses and antimicrobial treatment (26–29) and hinders direct isolation of bacteria from clinical specimens (30). This mechanism may also explain the low sensitivity (64%) of culture-based diagnosis observed in *Bordetella* infections (31). Taken together, bacterial culture results suggest that lesioned organs could be key diagnostic targets; however, the window for viable bacterial recovery is narrow, likely due to rapid tissue clearance and intracellular survival mechanisms. Relying solely on culture-based methods may lead to underdiagnosis, which may help explain why *Castellaniella* has historically been underreported.

*C. ginsengisoli* was not recovered on agar from some lesioned organs; however, other bacteria were obtained on culture from some organs, including *Achromobacter xylosoxidans*, *Aerococcus viridans,* and *Escherichia coli* (Supplemental Table 1). It is likely that *C. ginsengisoli* weakened the immune system, predisposing internal organs to secondary bacterial invasion. However, we did not sample the bursa of Fabricius to assess lymphoid cell loss and validate this theory. While the specific mechanisms hypothesized in this study remain to be elucidated, the successful isolation of pure *C. ginsengisoli* from 7 birds (3 SC and 4 IM) presenting clinical signs of disease may provide sufficient evidence that this bacterium is a primary pathogen in chickens (Table 2). These results suggest that *C. ginsengisoli* can induce systemic or localized inflammation as a primary pathogen, independent of other potential co-infections.

Although the current model yielded valuable insights, this study has limitations. First, the oral challenge did not induce disease, which may be attributed to the lack of fasting before bacterial inoculation. As suggested by previous models, implementing an overnight fast before oral challenge may enhance the likelihood of bacterial invasion (32). Second, the current study did not evaluate the intranasal or choanal cleft route. These inoculation methods have successfully induced systemic invasion and joint colonization in the turkey *Staphylococcus* model (33), as well as septicemia and pneumonia in turkey *Pasteurella* models (23, 34). Although respiratory lesions were not observed in the present study, *Castellaniella* has been reported in canine pneumonia (7), indicating that species within this genus can manifest as respiratory pathogens. Third, the current study did not address the effect of various challenge doses on disease outcome. Reducing the inoculum dose may shift the clinical presentation to a milder, slower-progressing disease, thereby providing greater insight into the chronic, localized inflammatory form of the disease. Lastly, the current study was conducted on a small scale with a limited number of commercial chickens, which likely contributed to the lack of statistical significance in certain numerical trends.

## CONCLUSION

This study provides the first experimental evidence supporting the role *of Castellaniella ginsengisoli* as a primary pathogen in animal hosts, meeting the criteria for Koch’s postulates. Experimental infection via subcutaneous and intramuscular routes reproduced both acute systemic and chronic localized disease, resembling clinical presentations observed in naturally infected birds. The *in vivo* infection model established here provides a foundation for investigating pathogenicity, routes of transmission, and factors contributing to disease progression and host susceptibility. Our findings also highlight the need to reassess the pathogenic potential of environmental bacteria and the extent to which diagnostic limitations may contribute to their underrecognition as emerging pathogens.

## ACKNOWLEDGEMENTS

We thank the Bacteriology and Molecular sections of the Athens Veterinary Diagnostic Laboratory (AVDL) for their technical support, and the Poultry Diagnostic and Research Center (PDRC) for providing bacterial isolates, research facilities, and technical assistance. This study was supported by start-up funds awarded to G.M. by the College of Veterinary Medicine, University of Georgia, and by internal funding through the University of Georgia Clinical Studies Program.

## Supplemental Materials

Supplemental Table 1. Bacterial species recovered from organ tissues of commercial chickens experimentally challenged with *C. ginsengisoli*.

Supplemental Table 2. Individual gross lesion scores in the liver, spleen, and leg of commercial chickens following *C. ginsengisoli* challenge.

Supplemental Figure 1. Liver lesion scoring. (A) Score 1. Normal. (B) Score 2. Mild hepatomegaly with few white foci and/or hemorrhages. (C) Score 3. Hepatomegaly with diffuse small white foci and/or hemorrhages. (D) Score 4. Hepatomegaly with diffuse medium to large white foci and/or hemorrhages.

Supplemental Figure 2. Spleen lesion scoring. (A) Score 1. Normal. (B) Score 2. Mild to moderate splenomegaly with few white foci and/or hemorrhages. (C) Score 3. Splenomegaly with diffuse medium- to large white foci and/or hemorrhages (D) Score 4. Complete coagulative necrosis.

Supplemental Figure 3. Leg lesion scoring. (A) Score 1. Normal. (B) Score 2. Single-side femoral head necrosis. (C) and (D) Score 4. Bilateral tenosynovitis with turbid yellow fluid accumulation.

## REFERENCES

1. Kim MK, Srinivasan S, Kim YJ, Yang DC. 2009. Castellaniella ginsengisoli sp. nov., a beta-glucosidase-producing bacterium. Int J Syst Evol Microbiol 59:2191–4.

2. Spain AM, Peacock AD, Istok JD, Elshahed MS, Najar FZ, Roe BA, White DC, Krumholz LR. 2007. Identification and isolation of a Castellaniella species important during biostimulation of an acidic nitrate- and uranium-contaminated aquifer. Appl Environ Microbiol 73:4892–904.

3. Yang C-W, Liu C, Chang B-V. 2020. Biodegradation of Amoxicillin, Tetracyclines and Sulfonamides in Wastewater Sludge. Water 12.

4. Wang W, Wang L, Shao Z. 2010. Diversity and abundance of oil-degrading bacteria and alkane hydroxylase (alkB) genes in the subtropical seawater of Xiamen Island. Microb Ecol 60:429–39.

5. Wiersma L, Reubsaet F, Wolfe A, de Jong P, Gröne A. 2011. Unilateral granulomatous orchitis in a harbour porpoise (Phocoena phocoena): a case report. Tijdschrift Voor Diergeneeskunde 136:94–98.

6. Thompson R, Gebhart CJ, Armién AG, Olsen K, Marthaler D, Rasmussen JM, Wolf TM, Wünschmann A. 2015. Fatal suppurative inflammation in Daurian pikas (Ochotona dauurica) naturally infected with Castellaniella ginsengisoli–like bacteria. Journal of Zoo and Wildlife Medicine 46:560–564.

7. Bilhalva LC, Yacoub MN, Dos Santos AP, Manley SR, Guasch PM, Krumbeck JA, Brinker EJ, Martinez-Romero G, Conrado FO, Knoll JS. 2026. First report of Castellaniella spp. infection in dogs and the genomic evidence of a novel species. Journal of Applied Microbiology 137:lxag033.

8. Luo Y-C, Reith A, Armwood B, Baldwin L, Thompson M, Bowers R, Lobsinger C, Roney S, Grogan K, Shepherd E. 2024. Association of Castellaniella spp. with mortality events in broiler breeders. Avian Diseases 68:327–333.

9. Luo Y-C, Nicholds J, Mortimer TD, Maboni G. 2025. Complete genome sequences of Castellaniella ginsengisoli associated with mortality events in avian species. Microbiology Resource Announcements 14:e00703–24.

10. Luo Y-C, Allen T, Nicholds J, Ard M, Mortimer TD, Maboni G. 2026. Phenotypic and genomic characterization of Castellaniella ginsengisoli, an emerging pathogen associated with disease in birds. Microbiology Spectrum:e03197–25.

11. Farah Nadia O, Xiang LY, Lie LY, Chairil Anuar D, Mohd Afandi MP, Azhari Baharuddin S. 2015. Investigation of physico-chemical properties and microbial community during poultry manure co-composting process. J Environ Sci (China) 28:81–94.

12. Relman D. 1993. Universal bacterial 16S rDNA amplification and sequencing. Diagnostic molecular microbiology:489–495.

13. Kovacs L, Domafoldi G, Bertram PC, Farkas M, Konyves LP. 2025. Biosecurity Implications, Transmission Routes and Modes of Economically Important Diseases in Domestic Fowl and Turkey. Vet Sci 12.

14. Szafraniec GM, Szeleszczuk P, Dolka B. 2020. A Review of Current Knowledge on Staphylococcus agnetis in Poultry. Animals (Basel) 10.

15. Sorour HK, Shalaby AG, Abdelmagid MA, Hosny RA. 2023. Characterization and pathogenicity of multidrug-resistant coagulase-negative Staphylococci isolates in chickens. Int Microbiol 26:989–1000.

16. Shokry M, Bosila M, Abd El-Ghany WA, Redwan I, Amer M. 2018. Pathogenicity of Coagulase Negative Staphylococcus chicken isolates to 10 Days Old Broiler Chickens. Egyptian Journal of Veterinary Sciences 49:49–57.

17. Hinshaw W, McNeil E. 1952. Staphylococcosis (synovitis) in turkeys. Poultry Science 31:320–327.

18. Thanchomnang T, Rodpai R, Thinnabut K, Boonroumkaew P, Sadaow L, Tangkawanit U, Sanpool O, Janwan P, Intapan PM, Maleewong W. 2023. Characterization of the bacterial microbiota of cattle ticks in northeastern Thailand through 16S rRNA amplicon sequencing. Infect Genet Evol 115:105511.

19. Rhoades KR. 1964. The microscopic lesions of acute fowl cholera in mature chickens. Avian Diseases 8:658–665.

20. Gustafson C, Cooper G, Charlton B, Bickford A. 1998. Pasteurella multocida infection involving cranial air spaces in white leghorn chickens. Avian diseases:413–417.

21. Woo Y-K, Kim J-H. 2006. Fowl cholera outbreak in domestic poultry and epidemiological properties of Pasteurella multocida isolate. The Journal of Microbiology 44:344–353.

22. Petruzzi B, Dalloul RA, LeRoith T, Evans NP, Pierson FW, Inzana TJ. 2018. Biofilm formation and avian immune response following experimental acute and chronic avian cholera due to Pasteurella multocida. Vet Microbiol 222:114–123.

23. Prantner M, Harmon B, Glisson J, Mahaffey E. 1990. Septicemia in vaccinated and nonvaccinated turkeys inoculated with Pasteurella multocida serotype A: 3, 4. Veterinary pathology 27:254–260.

24. Bojesen AM, Nielsen OL, Christensen JP, Bisgaard M. 2004. In vivo studies of Gallibacterium anatis infection in chickens. Avian Pathol 33:145–52.

25. Paudel S, Alispahic M, Liebhart D, Hess M, Hess C. 2013. Assessing pathogenicity of Gallibacterium anatis in a natural infection model: the respiratory and reproductive tracts of chickens are targets for bacterial colonization. Avian Pathol 42:527–35.

26. Lamberti Y, Surmann K. 2021. The intracellular phase of extracellular respiratory tract bacterial pathogens and its role on pathogen-host interactions during infection. Curr Opin Infect Dis 34:197–205.

27. Lamberti Y, Gorgojo J, Massillo C, Rodriguez ME. 2013. Bordetella pertussis entry into respiratory epithelial cells and intracellular survival. Pathog Dis 69:194–204.

28. Lamberti YA, Hayes JA, Perez Vidakovics ML, Harvill ET, Rodriguez ME. 2010. Intracellular trafficking of Bordetella pertussis in human macrophages. Infect Immun 78:907–13.

29. Pickrum AM, Riegert MO, Wells C, Brockman K, Frank DW. 2022. The in vitro replication cycle of Achromobacter xylosoxidans and identification of virulence genes associated with cytotoxicity in macrophages. Microbiology Spectrum 10:e02083–22.

30. Bromberg K, Tannis G, Steiner P. 1991. Detection of Bordetella pertussis associated with the alveolar macrophages of children with human immunodeficiency virus infection. Infection and immunity 59:4715–4719.

31. Lee AD, Cassiday PK, Pawloski LC, Tatti KM, Martin MD, Briere EC, Tondella ML, Martin SW, Clinical Validation Study G. 2018. Clinical evaluation and validation of laboratory methods for the diagnosis of Bordetella pertussis infection: Culture, polymerase chain reaction (PCR) and anti-pertussis toxin IgG serology (IgG-PT). PLoS One 13:e0195979.

32. Lee CW, Wilkie IW, Townsend KM, Frost AJ. 2000. The demonstration of Pasteurella multocida in the alimentary tract of chickens after experimental oral infection. Veterinary Microbiology 72:47–55.

33. Jensen M, Downs W, Morrey JD, Nicoll T, LeFevre S, Meyers C. 1987. Staphylococcosis of turkeys. 1. Portal of entry and tissue colonization. Avian Diseases:64–69.

34. Matsumoto M, Strain J, Engel H. 1991. The fate of Pasteurella multocida after intratracheal inoculation into turkeys. Poultry science 70:2259–2266.

